# Effects of Early Life Subtherapeutic Antibiotics on the Gut Microbiome and Bone Development

**DOI:** 10.64898/2026.12.18.775376

**Authors:** Megan Hennessy, Meifan Zhang, Martin J. Blaser, Carole Le Henaff, Nicola C. Partridge

## Abstract

Early life antibiotic exposure can disrupt the developing gut microbiome during a critical window of postnatal development, potentially influencing skeletal growth. This study investigated the effects of early life short term (approximately E18 to P7) low-dose penicillin (LDP) exposure on bone development and the gut microbiome in mice. LDP minimally increased body weight in male mice at P14, without affecting body or femur length. DEXA-PIXImus detected no differences in bone mineral density (BMD). Nano-computed tomography (nCT) revealed persistent, sex-dependent changes in bone microarchitecture. Female mice exhibited increased trabecular and cortical thickness and altered BMD, while males showed reduced cortical porosity. LDP also altered the expression of osteoblast- and osteoclast-related genes in the tibia, particularly in males at P7 and in females at P56. Despite the observed differences in bone microarchitecture and gene expression, serum concentrations of the bone formation marker, P1NP, were unchanged in females. Cecal microbiome analysis showed significant transient alterations in microbial community structure, particularly in females, which recovered by young adulthood. These findings demonstrate that transient early-life microbiome perturbation from LDP exposure could lead to long-term, sex-dependent effects on bone microarchitecture and gene expression. However, further evidence is needed to determine the exact mechanism by which LDP may affect bone development.

## 1. Introduction

The gut microbiome comprises all the microorganisms which colonize the gastrointestinal tract^(1)^. Together, these microorganisms establish a symbiotic relationship with the host and have been described as a "second genome" because of their extensive influence on host physiology^(2)^. The gut microbiome influences multiple physiological processes, including immune development and regulation^(3)^, energy metabolism^(4)^, vitamin synthesis^(5)^, and nutrient digestion and absorption^(6)^.

Antibiotic use is among the leading causes of gut microbiome dysbiosis, resulting in alterations in microbial diversity, community structure, and metabolic activity f). Low doses of antibiotics are routinely administered to livestock to improve feed efficiency, a practice known as growth promotion^(7)^. Previous studies in mice have also shown that low dose antibiotic exposure led to altered fat and bone metabolism^(8–12)^.

Early-life bone modeling is a critical stage for bone quality throughout life, since adult bone mass depends on the peak attained during development^(13)^. Many external factors may influence bone mass, including dietary nutrition and exercise, as well as internal factors such as genetic predisposition and sex^(13, 14)^. A disturbance in initial bone growth trajectory may impair skeletal development, reduce bone mass, and increase fracture risk and osteoporosis later in life^(15)^.

Previous studies have shown that antibiotic exposure causes significant dysbiosis of the gut microbiome, with lasting consequences for bone and fat metabolism. In male mice, 16–20-week subtherapeutic penicillin exposure initiated either at birth or at weaning increased fat mass, with more pronounced effects observed following exposure from birth^(9)^. Female mice also showed increased bone mineral density, with a greater increase when exposed from birth^(9)^ while there were no effects in males. The greater skeletal effects of antibiotic exposure beginning at birth underscore the importance of early developmental periods in establishing a healthy gut microbiome and in bone development. Furthermore, the differing responses observed in males and females provide evidence that the effects of antibiotic-induced dysbiosis on bone metabolism are sex-dependent. However, the developmental mechanisms by which antibiotic-induced microbial dysbiosis affect skeletal growth and bone metabolism during postnatal development have not been well-characterized. In this study, we aimed to determine how short-term exposure to low-dose penicillin (LDP) during late gestation to very early life influences skeletal development and bone gene expression throughout postnatal growth in a murine model. To accomplish this, we exposed dams to LDP during late gestation and early life of the pups, and the offspring were evaluated at multiple developmental times. We hypothesized that LDP would transiently perturb the microbiome and produce age-dependent effects on skeletal growth and bone metabolism that persist beyond the period of antibiotic exposure.

## 2. Materials and methods

### 2.1. Animals and antibiotic exposure

Wild type male and female C57Bl6/N mice were purchased from Taconic Farms (Germantown NY) and received at 7-weeks old. Animals were on a 12-hour light/dark cycle in racks with in-cage water access and free-fed 5053 PicoLab Rodent Diet 20. All experimental protocols and procedures were done in compliance with the Institutional Animal Care and Use Committee of Rutgers University (Protocol # PROTO201900013). Female mice were weighed before being placed in single breeding pairs at ∼8 weeks old. One week after initial placement, female mice were weighed every other day to track progression of possible pregnancy. Once pregnancy was confirmed by a steady weight increase, males were removed from the cage. A 50% increase from the initial weight was estimated to be embryonic day 14 (E14). According to this estimation, normal or antibiotic water was started on E18.

Dams were administered normal or antibiotic water starting on E18 and continued until pups were 7 days postnatal (P7). Of the 24 single-housed pregnant dams, 14 were administered normal water and 10 were administered antibiotic water (6.67 mg/L, Penicillin G, Sigma Aldrich). Normal and antibiotic water were replaced every other day to ensure the potency of the antibiotic and to reduce contamination. When pups reached P7, antibiotic water bottles were removed, and all mice received acidified water from the rack.

Pups were weaned at P21 and male and female pups were separated and remained only with their littermates. At P7, P14, and P21, one male and one female pup from each litter were euthanized for collection of bones (femurs, tibiae, lumbar vertebrae), cecal contents, and serum. All mice remaining in litters after the three early life timepoints were euthanized at P56. All pups were weighed weekly until euthanasia. All pups from litters of less than six pups were followed for eight weeks and euthanized at P56 to avoid early life litter effects.

At euthanasia, mice were first anesthetized with a lethal dose of ketamine (150 mg/kg)/ xylazine (15 mg/kg) administered via intraperitoneal injection, body length (from the tip of the nose to the end of the body, without the tail) measured and bone mineral density (BMD) assessed by DEXA-PIXImus. P7 neonatal mice were euthanized by decapitation and P14, P21, and P56 mice were euthanized by cervical dislocation after blood collection.

### 2.2. DEXA-PIXImus

Prior to mouse assessments, the phantom was measured to calibrate the DEXA-PIXImus. The program for bone mineral density measurement consists of short pulses of X-ray beams at low and high energy. The Low Energy (LE) current is at 0.5 mA at 35 kV voltage for 15 seconds, and the High Energy (HE) current is at 0.5 mA at 80 kV voltage for 3 seconds. An anesthetized mouse was placed in the prone position according to the orientation on the specimen tray. The spine was gently straightened, and the tail placed in the tray, avoiding overlap with any other body part. The legs were moved away from the body with the front legs at a 45° angle to the spine and the back legs at a 90° angle from the spine, also ensuring body parts do not overlap for a clear measurement. Measurements of BMD were of the whole body (entire body, excluding the skull), right femur (from the hip to the middle of the kneecap), right tibia (from the middle of the kneecap to the middle of the ankle), and lumbar vertebrae (from the ribs to the hips). BMD measures are expressed as g/cm^2^.

### 2.3. Serum Analysis

Blood was collected at euthanasia by decapitation (P7) or cardiac puncture (P14, P21, P56) following a lethal dose of ketamine/xylazine. Blood was stored in BD 365963 Microtainer Blood Collection Tubes with Microgard Closure and left to clot at room temperature, then centrifuged at 2,300 g for 10 minutes. The serum in the top layer was collected with a pipette, stored in 1.5 ml Eppendorf tubes, and frozen at -80°C until use. N-terminal propeptide of type 1 procollagen (P1NP) levels was determined by ELISA (Immunodiagnostic Systems Inc.) according to the manufacturer’s instructions.

### 2.4. Nano-Computed Tomography (nCT)

At euthanasia, the right femur and lumbar vertebrae of P21 and P56 mice were collected. The right femur was dislocated at the hip and cut at the midpoint of the kneecap, ensuring that half of the kneecap remained attached to the femur. The lumbar vertebrae were severed below the ribs and above the hips. Both samples were fixed in 70% ethanol and assessed with a high-resolution nano-computed tomography system (nCT, Bruker SkyScan 1272, Sky Scan, Ltd., Kartuizersweg, Kontich, Belgium). All scans were done using the same parameters to be able to compare the bone microarchitecture at these two ages. We were unable to conduct nCT at P7 and P14, since the bones are less mineralized and this would require the use of new parameters/protocol, making an accurate comparison at all ages more difficult. Specimens were scanned in batches of six at a nominal resolution (pixels) of 9.0 μm and 8.5 μm for femoral and vertebral samples, respectively. The samples were scanned with an X-ray voltage at 70 kV, current at 142 μA, and through an aluminum 0.5 mm filter. All images were reconstructed with a beam-hardening correction of 41 and Gaussian smoothing (factor 2) using NRecon (SkyScan). Trabecular and cortical BMD was calculated from binary images using a calibration curve generated from calcium hydroxyapatite standards. All datasets were well-positioned with Dataviewer. Bruker CTAn software (SkyScan) used to perform two- and three-dimensional analyses on trabecular and cortical bones with a thresholding range of 60-255 or 80-255 respectively. The nCT measurement parameters were as described^(16)^. Assessment of femoral cortical bone microarchitecture of the mid-diaphysis began directly distal to the third trochanter at volumes of 900 μm (100 slices) for P21 and 1800 μm (200 slices) for P56. Analysis of femoral trabecular bone microarchitecture of the mid-metaphysis began approximately 20 slices below the growth plate at volumes of 1800 μm (200 slices) for P21 and 2700 μm (300 slices) for P56. In the mid-metaphysis, measures of cortical bone microarchitecture were also taken starting approximately 900 μm (100 slices) below the region selected for the trabecular bone analysis and stopping at the same endpoint. Assessment of the trabecular bone microarchitecture of the lumbar vertebrae consisted of the volume of one vertebra (L4-L5) from one growth plate to the other (approximately 1800 μm, 200 slices).

### 2.5. RNA Extraction and Quantitative RT-PCR (qRT-PCR)

Tibiae were used for RNA isolation and analysis of osteoblast and osteoclast gene expression, with different techniques to accommodate bone size. At P7, P14, P21, and P56, one whole tibia was cleaned of soft tissue and frozen prior to RNA extraction. At P21 and P56, the other tibia was separated into bone marrow, trabecular area (distal and proximal ends of the tibia, severed approximately at the metaphysis) and cortical bone (diaphysis). Total RNA was extracted from the whole tibia, trabecular area and cortical bone using a Kinematica Polytron and TRIzol RNA extraction kit (Sigma Aldrich). Verso cDNA Synthesis kit (Thermo-Fisher Scientific) was used for reverse transcription from 1 μg of total RNA. Quantitative RT-PCR was performed in a LightCycler® 480 instrument (Roche) using SYBR® Green Master Mix as the fluorescent dye. Samples were tested in duplicate which were averaged per individual mouse. Relative expression of mRNA was calculated using the formula 2^-(ΔCt)^ normalized to geometric means of Ct values of *Gapdh*, *Hprt*, and *β-actin*^(17)^. Primers used for qRT-PCR are listed in **Supplementary Table 1**.

**Supplementary Table 1:**
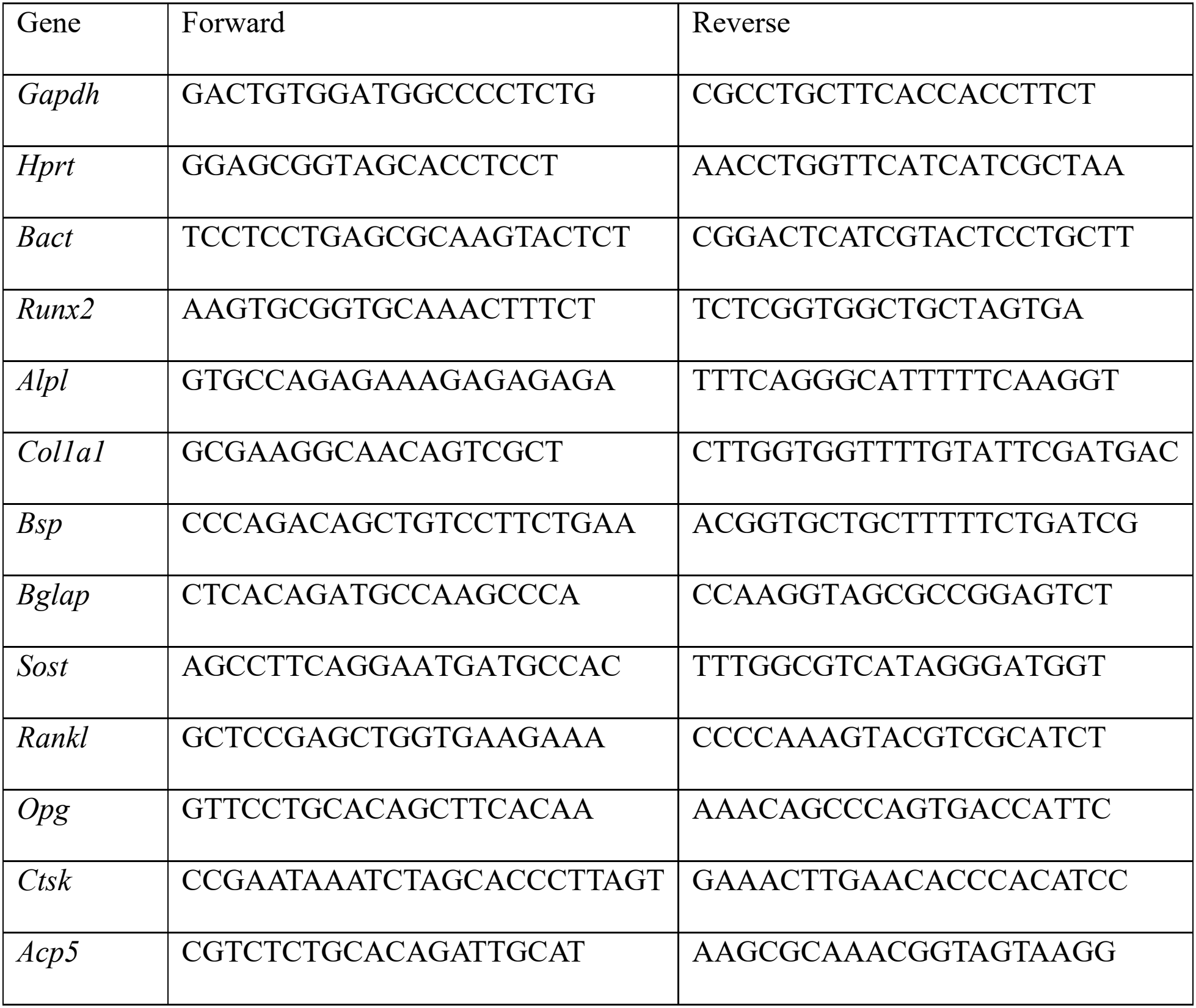
Mouse primers used for qPCR.

### 2.6. 16S rRNA sequencing and analysis

DNA was extracted from cecal contents using the DNeasy PowerSoil HTP 96 Kit (QIAGEN), according to the manufacturer’s instructions. An amplicon library of the bacterial 16S rRNA V4 region was obtained using barcoded fusion primers 515F/806R^(18)^. The DNA concentration of each amplicon was quantified using the Quant-iT PicoGreen dsDNA Assay Kit (Invitrogen, Waltham MA) and the SpectraMax iD3 microplate reader (Molecular Devices, San Jose CA). Samples were pooled and purified with the QIAquick PCR Purification Kit (QIAGEN), quantified using the Quant-iT dsDNA Assay Kit (high sensitivity) on a Qubit 2.0 Fluorometer (Life Technologies, Carlsbad CA), and then combined at equimolar concentrations to form the sequencing library. Paired-end sequencing (2×150 bp) of the constructed library was performed on the Illumina MiSeq platform (Illumina, San Diego CA) at Azenta Life Sciences (South Plainfield NJ). 16S rRNA amplicon sequencing data generated for this study have been deposited in Qiita (https://qiita.ucsd.edu) under accession number 16640.

Raw paired end reads with perfect matching of bases between forward and reverse sequences were retained, demultiplexed, filtered, and analyzed using the QIIME 2 v2024.10 pipeline as described^(19)^. Briefly, operational taxonomic units (OTUs) were identified using the DADA2 plugin with quality filtering to trim the first six bases of each sequence with quality score <35. Taxonomy was assigned to the sequences using a Naïve Bayes classifier trained on the SILVA 138 reference database at 99% OTU similarity^(20, 21)^.

Samples were rarefied to 9800 reads for assessing microbial α- and β-diversity differences; α-diversity was computed using the Shannon index^(22)^ to estimate both richness and evenness in a single equation. To assess the overall microbial community variation between samples, Bray-Curtis matrices were used for β-diversity analysis^(23)^. The multivariable association analysis with linear models (MaAsLin3)^(24)^ was implemented in R to detect significant differences between study groups in relative abundances of microbial taxa.

### 2.7. Data integration for Microbiome Analyses

We utilized a sparse Partial Least Squares (sPLS) regression framework^(25, 26)^ to identify associations between gut microbiome taxa (derived from 16S rRNA amplicon sequencing) and the expression of host bone genes measured by RT-qPCR. To mitigate spurious associations, OTUs were first filtered at the genus level to retain only those present in ≥30% of samples with mean relative abundance >0.1%. The retained OTU relative abundance data underwent centered log-ratio (CLR) transformation to account for compositionality. We then estimated the sPLS model to link these multicollinear microbial features with host covariates.

### 2.8. Statistical Analyses for Bone Assessments

At P7, P14, and P21, one female and one male pup represented each litter, as only these two pups were euthanized at each of these ages. At P56, the remaining pups from the litters from P7, P14 and P21 were euthanized as well as small litters whose pups were all euthanized at only this age. All data were analyzed at the litter level, and small litters at P56 are plotted in grey as the mean of the small litter values. Small litters did not affect any statistical analyses. Data are presented as mean ± S.D. with p-values between 0.05 and 0.1 indicated as numeric values and significant p-values shown as *: *p*<0.05, *\*\*:p<*0.01, *\*\*\*:p<*0.001, ****: *p*<0.0001. All datasets were tested for outliers and normal (Gaussian) distribution using a D’Agostino & Pearson test, Anderson-Darling test, Shapiro-Wilk test, and Kolmogorov-Smirnov test. Full timeline (P7, P14, P21, and P56) datasets were analyzed using either a 2-Way ANOVA or Mixed-Effects Analysis for normal or non-normal distributions respectively, both with Bonferroni corrections for multiple comparisons. Single timepoint datasets were analyzed using either a Welch’s t-test or Mann-Whitney nonparametric test for normal or non-normal distributions respectively. All statistical analyses were performed in GraphPad Prism Version 11.0.1 (99).

## 3. Results

To evaluate the effects of early life low-dose penicillin (LDP) exposure on the gut microbiome and bone development of young mice, pregnant dams received either LDP in nonacidified water or a normal nonacidified water (NAW control mice) starting on approximately embryonic day 18 (E18) until pups were 7 days postnatal (P7) (Figure 1A). Dams given NAW drank an average of 10.00 mL per day, while dams given LDP drank an average of 10.81 mL per day, resulting in an intake of ∼0.072 mg of penicillin G per day (data not shown).

**Figure 1:**
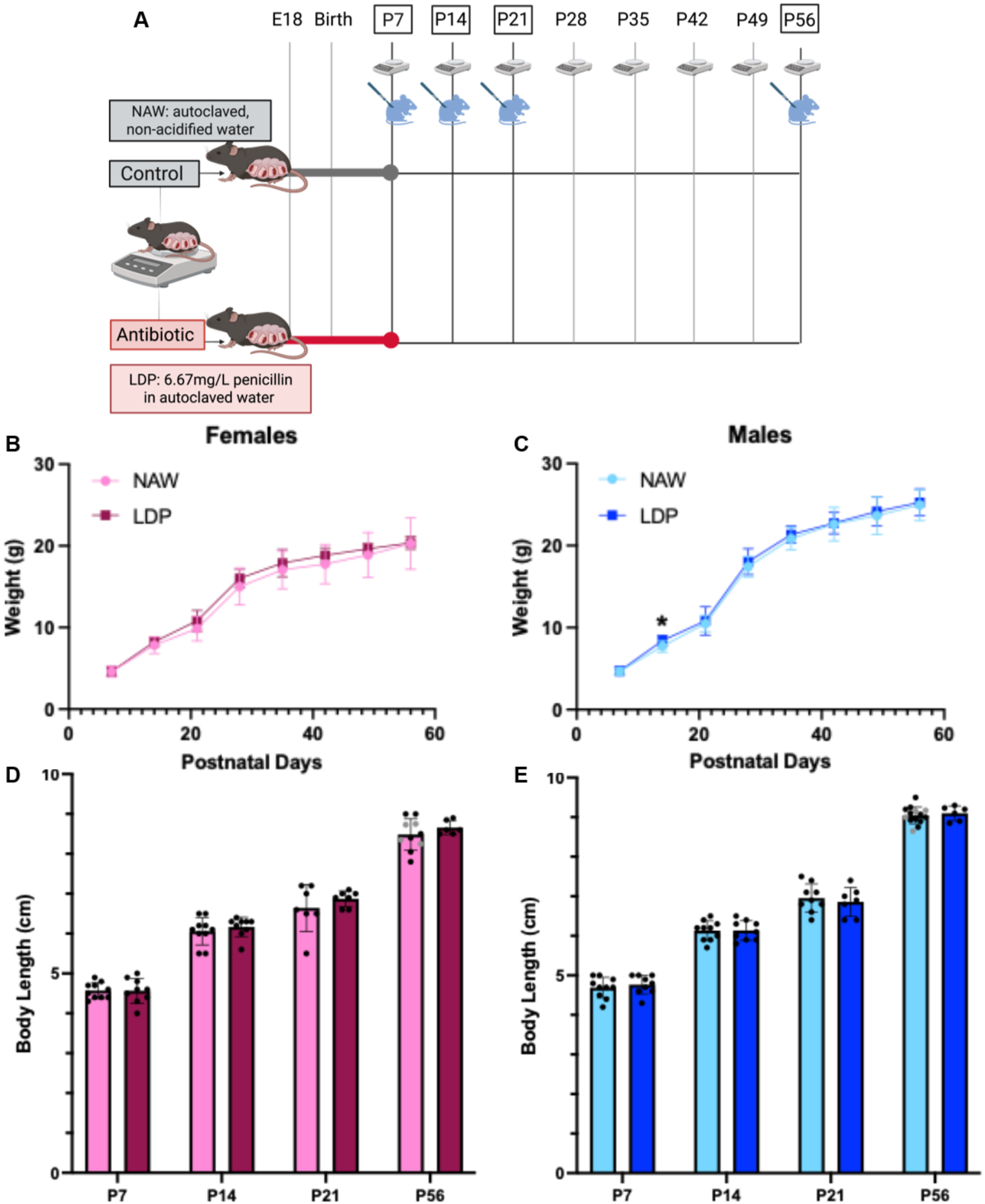
Experimental design and body weight. (A) Study design of mice receiving autoclaved, non-acidified water (NAW, grey) or low dose penicillin (LDP, red) in autoclaved NAW. Embryonic day 18 (E18) was estimated by consecutive weights of pregnant dams. Treatments were given from ∼E18 until pups were 7 postnatal days old (P7). Euthanasia and sample collection occurred when pups were P7, P14, P21 with one female and one male pup from each litter at each time point. Pups remaining from these litters were euthanized and samples were collected at P56, and entire litters of ≤6 pups were euthanized only at P56. Figure made using BioRender.com. (B-C) Pup body weight was measured in (B) females (pink) and (C) males (blue) weekly from P7 to P56 or at euthanasia. For 14 NAW litters (including 4 small litters), 10 LDP litters, results are shown as Mean ± SD and analyzed by repeated measure 2-way ANOVA with Bonferroni correction for multiple comparisons. Body length was measured in (A) female (pink) and (B) male (blue) mice at euthanasia. Results are shown as Mean ± SD and analyzed using Mixed-Effects Analysis with Bonferroni correction for multiple comparisons. Significant *p*-values are shown as *: *p*<0.05.

### 3.1. Low dose penicillin exposure minimally affects male body weight without any effect on body length or bone mineral density

Body weight of the pups was measured weekly from P7 through P56 or until euthanasia, whichever occurred sooner. Body weight in females (Figure 1B) and in males (Figure 1C) both increased with age, as expected. However, only in males, LDP exposure caused a significant increase in weight at P14 (Figure 1C). Body length in females (Figure 1D) and males (Figure 1E) increased over time, yet without significant differences resulting from LDP exposure. To confirm this finding, the femurs were measured at P7, P14, P21, and P56 in both sexes, and length also increased with age and were unaffected by LDP exposure at any age or sex (data not shown). Together, these findings demonstrate that early-life LDP exposure minimally increases body weight in males without significantly affecting overall skeletal growth of either sex.

At euthanasia, bone mineral density (BMD) was assessed by DEXA-PIXImus at all four ages (Supplemental Figure 2). The whole-body measurement is a representation of the total body composition, the lumbar vertebrae mostly represent trabecular bone, the femur is rich in both trabecular and cortical bone, and the tibia is comprised mainly of cortical bone. As expected, the BMD increased with age in the whole body (Supplemental Figure 1A-B), lumbar vertebrae (Supplemental Figure 1C-D), femurs (Supplemental Figure 1E-F) and tibiae (Supplemental Figure 1G-H) but without differences between the NAW and LDP groups in either sex at any age. However, DEXA-PIXImus measurements are only accurate in mice weighing >10 g; mice at P7 and P14 are below that weight.

### 3.2. Early life LDP exposure increases trabecular thickness at P21 and cortical BMD at P56 in females

The bone microarchitecture of the P21 and P56 mice was assessed by nano computed tomography (nCT), but bones at P7 and P14 are less mineralized and could not be tested with our standard protocol. Bone microarchitecture was affected by LDP exposure in female mice. In the metaphyseal trabecular bone in the secondary spongiosa of the femur, P21 female mice exposed to LDP presented no change in bone volume (BV/TV, Figure 2A) but an increase in trabecular thickness (Tb.Th, Figure 2B) without any changes in trabecular separation (Tb.Sp, Figure 2C) or trabecular number (Tb.N, Figure 2D), but the BMD was decreased (Figure 2E). In contrast, in males, there were no differences in any of the parameters at P21 (Figure 2F-J). At P56, trabecular thickness tended to remain elevated in the LDP-exposed female mice (Figure 2L) without any changes in bone volume (BV/TV, Figure 2K), Tb.Sp (Figure 2M) or Tb.N (Figure 2N). The BMD had normalized at P56 (Figure 2O). Similar to P21, at P56, LDP-exposed male mice did not have any femur trabecular bone phenotype with unchanged trabecular bone volume (Figure 2P), thickness (Figure 2Q), separation (Figure 2R), number (Figure 2S) or BMD (Figure 2T). In summary, LDP exposure resulted in persistent increases in female trabecular bone thickness while only minimal effects in males, indicating a sex-dependent response to early-life antibiotic exposure.

**Figure 2:**
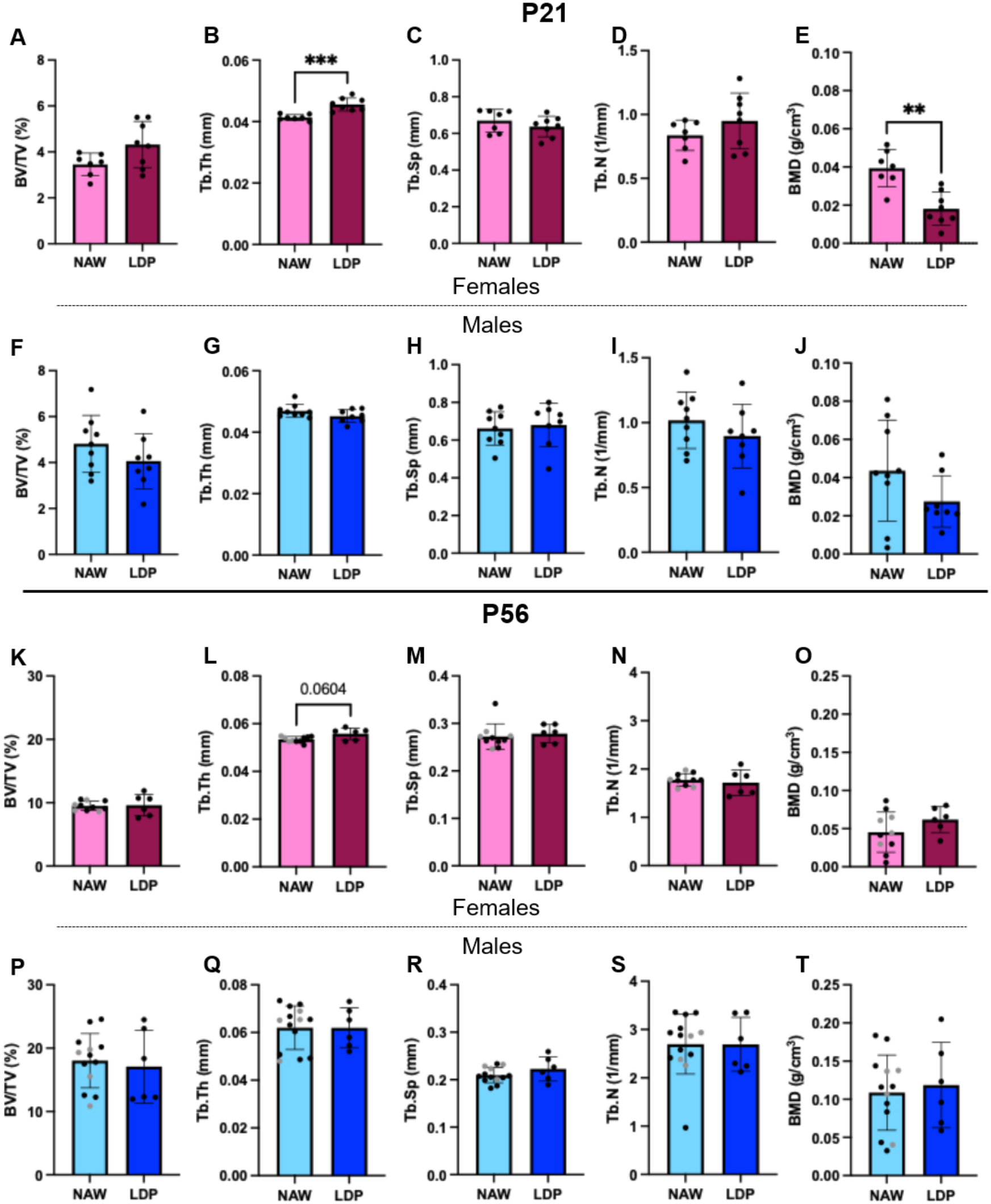
Bone microarchitecture of femoral trabecular bone. (A-J) Femurs of P21 mice were prepared for high-resolution nCT and a 1800 μm volume was examined for trabecular bone microarchitecture: (A) trabecular bone volume (BV/TV), (B) trabecular thickness (Tb.Th), (C) trabecular separation (Tb.Sp), (D) trabecular number (Tb.N) and (E) bone mineral density (BMD) in female mice; and (F) BV/TV, (G) Tb.Th, (H) Tb.Sp, (I) Tb.N and (J) BMD in male mice. (K-T) A 2700 μm volume in femurs of P56 mice was examined for trabecular bone microarchitecture: (K) BV/TV, (L) Tb.Th, (M) Tb.Sp, (N) Tb.N and (O) BMD in female mice; and (P) BV/TV, (Q) Tb.Th, (R) Tb.Sp, (S) Tb.N and (T) BMD in male mice. 6-14 litters per group. Results are Mean ± SD, and datasets were tested for normality before using either Welch’s *t* test or Mann-Whitney nonparametric test. Exact *p*-values between 0.1 and 0.05 are indicated and significant *p*-values are shown as *: *p*<0.05 and *\*\*:p<*0.01. Pups from small litters (≤6 pups) were euthanized at P56, results were pooled by litter and are plotted in grey: NAW (control) females n=4, LDP females n=0, NAW males n=4, LDP males n=0

Similar to the femurs, in the vertebrae, P21 females who had been exposed to LDP showed no changes in bone volume (Supplemental Figure 2A) or trabecular number (Supplemental Figure 2D). However, they displayed increased trabecular thickness (Tb.Th, Supplemental Figure 2B) and separation (Tb.Sp, Supplemental Figure 2C), as well as BMD (Supplemental Figure 2E). These observations suggest an increased bone turnover rate with osteoblast activation and higher osteoclast activity. Trabecular bone in vertebrae of LDP-exposed P21 male mice (Supplemental Figure 2F-J) remained unaffected, consistent with the bone microarchitecture phenotype in femurs. At P56, the trabecular bone phenotype is normalized in vertebrae in female mice exposed to LDP with no changes in BV/TV, Tb.Th, Tb.N, or BMD (Supplemental Figure 2K-L and 2N-O) while there is a tendency to increased trabecular separation (Supplemental Figure 2M). As above, LDP exposure had no effect on vertebrae of male mice at P56 (Supplemental Figure 2P-T). Overall, early-life LDP exposure induced short-term alterations in vertebral trabecular bone in female mice at P21, with a tendency persisting into adulthood at P56.

At P21, LDP-exposed female mice did not present any bone phenotype in their cortical bone without changes in cortical thickness (Ct.Th, Figure 3A), porosity (Figure 3B) or bone mineral density (BMD, Figure 3C) in either metaphyses or diaphyses (Figure 3D-F). However, there was a tendency to a decrease in cortical porosity in diaphysis (Figure 3E). Similar to female mice, LDP exposure did not affect male cortical bone in either metaphysis (Figure 3G-H) or diaphysis (Figure 3J-L). At P56, LDP-exposed female mice showed increased cortical thickness (Figure 3M) and BMD (Figure 3O) and decreased cortical porosity (Figure 3N), suggesting higher bone formation and lower osteoclast activity in the metaphysis. In the diaphysis of these mice, only the BMD is increased (Figure 3R) without any changes in the cortical thickness (Figure 3P) or porosity (Figure 3Q). Similar to P21, the cortical bone in LDP-exposed males remained unaffected with mostly no changes in the metaphysis (Figure 3S-U), except decreased cortical porosity (Figure 3T) and no changes in the diaphysis (Figure 3V-X). These findings indicate that the metabolic consequences of early life LDP in cortical bone emerge primarily in adulthood and are more significant in females than males.

**Figure 3:**
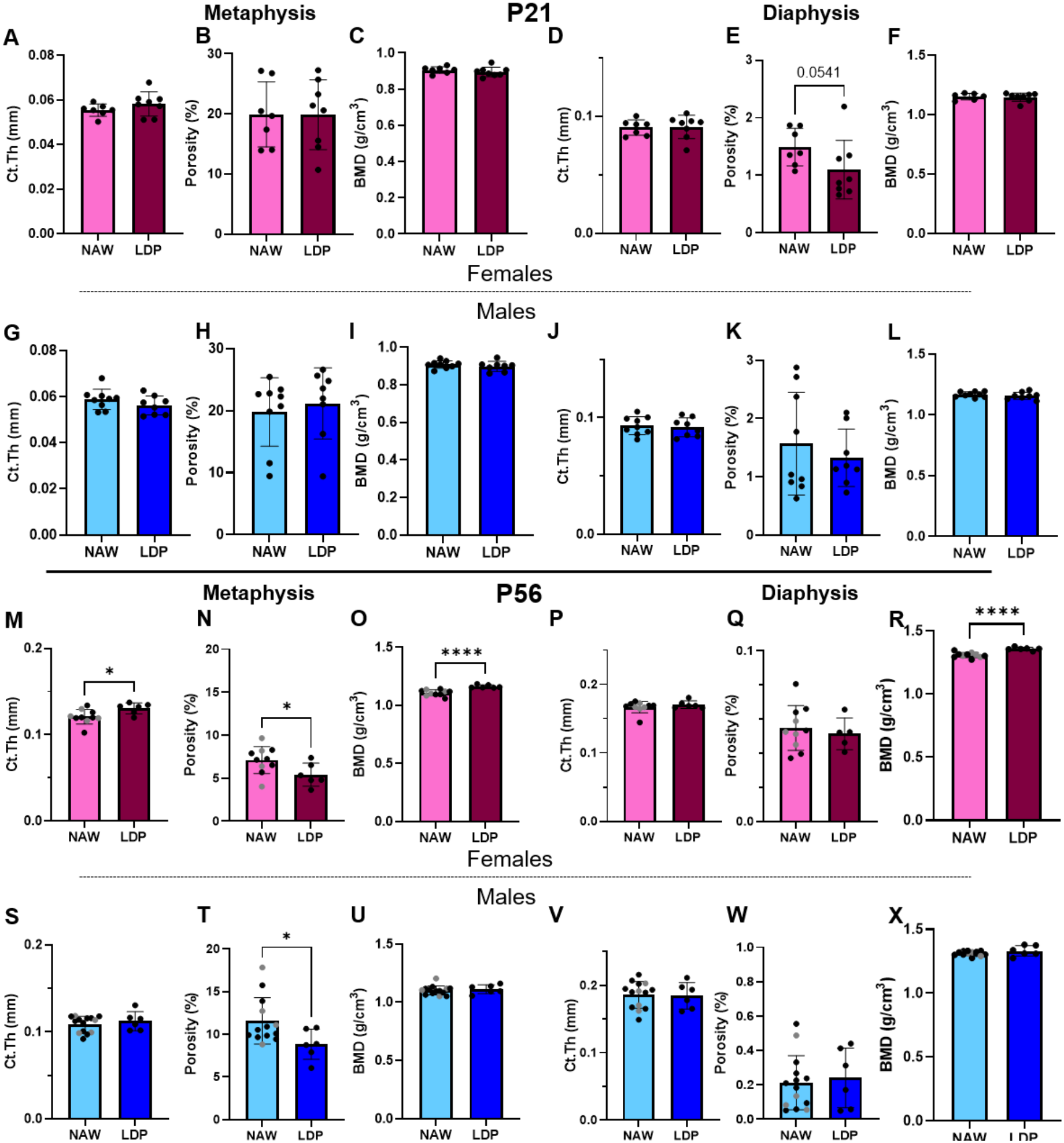
Femoral cortical bone. (A-F) Femurs of P21 female mice were prepared for high-resolution nCT and a 900 μm volume was examined for cortical bone in the metaphysis : (A) cortical thickness (Ct.Th), (B) cortical porosity, (C) cortical bone mineral density (BMD) ; and in the diaphysis : (D) Ct.Th, (E) porosity, (F) BMD. As above, (G-L) femurs of P21 male mice were examined for cortical bone in the metaphysis : (G) Ct.Th, (H) porosity, (I) cortical BMD ; and in the diaphysis (J) Ct.Th, (K) porosity, (L) BMD. (M-R) Femurs of P56 female mice were prepared for high-resolution nCT and a 1800 μm volume was examined for cortical bone in the metaphysis : (M) Ct.Th, (N) cortical porosity, (O) cortical bone mineral density (BMD) ; and in the diaphysis : (P) Ct.Th, (Q) porosity, (R) BMD. As above, (S-X) femurs of P56 male mice were examined for cortical bone in the metaphysis : (S) Ct.Th, (T) porosity, (U) cortical BMD ; and in the diaphysis (V) Ct.Th, (W) porosity, (X) BMD. 6-14 litters per group. Results are shown as Mean ± SD, and datasets were tested for normality before using either Welch’s *t* test or Mann-Whitney nonparametric test. Exact *p*-values between 0.05 and 0.1 are indicated and significant *p*-values are shown as *: *p*<0.05 and ****: *p*<0.0001. Pups from small litters (≤6 pups) were euthanized at P56, results were pooled by litter and are plotted in grey : NAW females n=4, LDP females n=0, NAW males n=4, LDP males n=0.

### 3.3. Gene expression is altered by LDP exposure in P7 males

To better understand the influence of LDP exposure on bone development, RNA was extracted from one whole tibia of female and male mice at P7, P14, P21, and P56 to determine expression of genes involved in bone formation and resorption.

*Runx2* expression in the tibia increased over time in both NAW and LDP females and males (Figure 4A) without any differences based on treatment, except in P7 males with increased expression (Figure 4B). In female mice, alkaline phosphatase (*Alpl*, Figure 4C) gene expression peaked at P21, and was not affected by LDP exposure. In the males, however, *Alpl* expression peaked at P14 (Figure 4D), and LDP exposure tended to increase *Alpl* expression at P7. Type I collagen (*Col1a1*) expression was not affected by LDP exposure in either females (Figure 4E) or males (Figure 4F) from P7 to P56. In females, *Col1a1* expression was similar from P7 to P21 and decreased at P56, while in males, relative expression of *Col1a1* was elevated at P7 and P14 and subsequently decreased (Figure 4F). Bone sialoprotein (*Ibsp*) expression was similar from P7 to P56 and was unaffected by LDP exposure from P7 to P56 in females (Figure 4G). However, in males, *Ibsp* expression increased from P7 to P21 and decreased at P56 (Figure 4H). Expression of *Ibsp* tended to increase over time but without any LDP exposure effect. The pattern of lifespan expression of osteocalcin (*Bglap*) was similar in both sexes (Figure 4I-J), peaking around P14. *Bglap* expression in P7 females exposed to LDP tended to increase (Figure 4I), but there were no LDP exposure-caused differences at P14, P21, or P56. In males, there were no differences at any age (Figure 4J). Sclerostin (*Sost*) gene expression was not altered by LDP exposure in either sex or age (Figure 4K-L). Interestingly, its expression peaks at P21 in females (Figure 4K) and at P56 in males (Figure 4L). Based on these data, LDP exposure transiently altered an early osteogenic marker in male mice during development.

**Figure 4:**
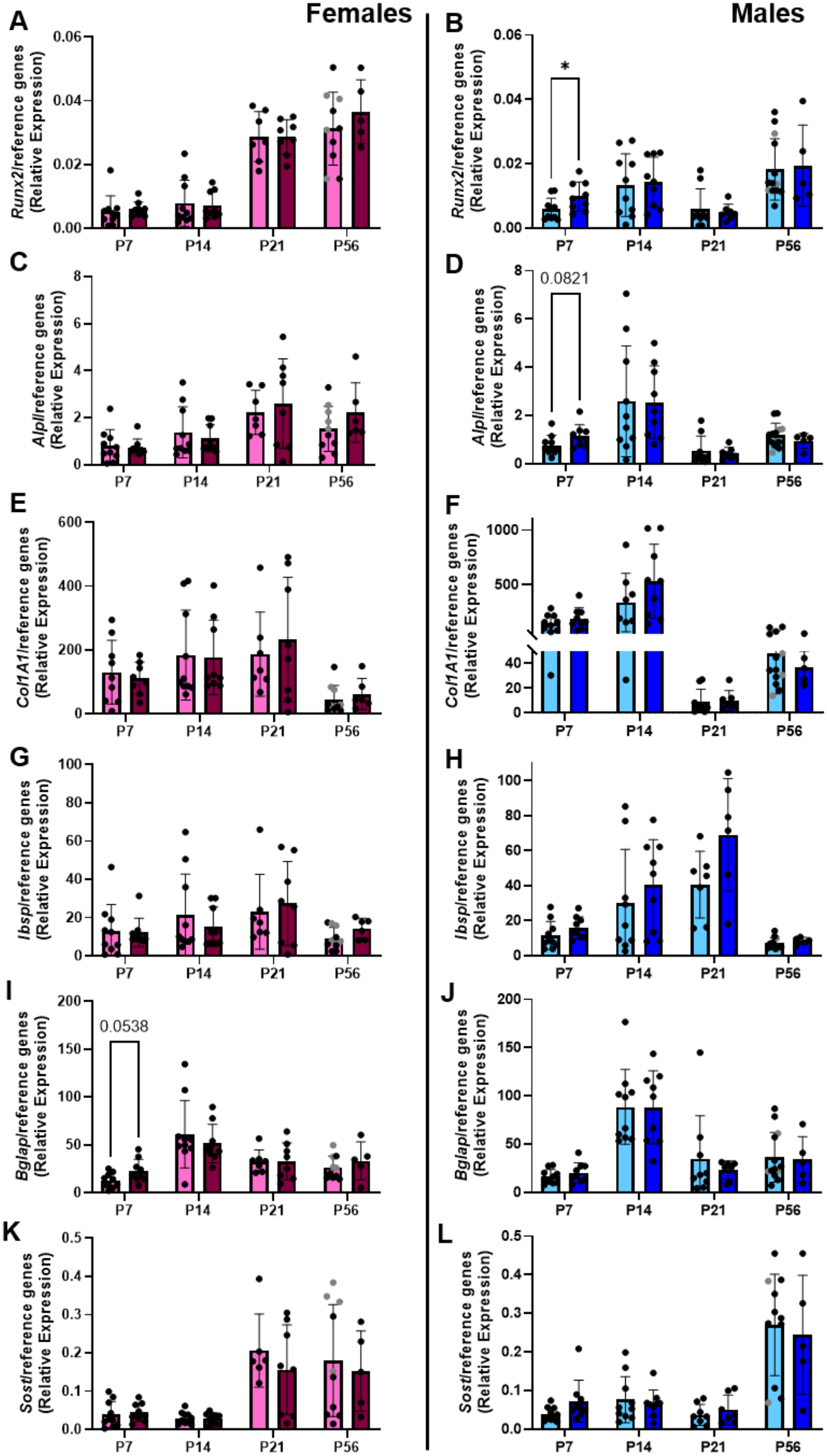
Osteoblastic gene expression in the whole tibia over time. Total RNA was isolated from one whole tibia from each animal and qRT-PCR was performed. In female (pink) and male (blue) mice, osteoblastic gene expression was assessed for (A-B) *Runx2*, (C-D) *Alpl,* (E-F) *Col1a1*, (G-H) *Ibsp,* (I-J) *Bglap,* and (K-L) *Sost.* 6-13 litters per group. Results are shown as Mean ± SD and analyzed using Mixed-Effects Analysis with Bonferroni correction for multiple comparisons. Exact *p*-values between 0.05 and 0.1 are indicated and significant *p*-values are shown as *: *p*<0.05. Pups from small litters (<6 pups) were euthanized at P56, results were pooled by litter and are plotted in grey : NAW females n=4, LDP females n=0, NAW males n=3, LDP males n=0.

To determine the effects of LDP exposure on bone resorption, genes involved in bone turnover (*Rankl* and *Opg*) and osteoclast function (*Acp5* and *Ctsk*) were assessed. RANK ligand (*Rankl*, receptor activator of nuclear factor kappa-B ligand) is a protein produced by mature osteoblasts which induces osteoclastogenesis by binding to its receptor (RANK) on osteoclast progenitors^(27)^. In females, *Rankl* expression increased from P7 to P56 (Figure 5A), and there were no differences with LDP exposure at any age. For males, expression of *Rankl* peaked at P56 (Figure 5B), and there was a significant increase in expression in the LDP-exposed mice at P7. Notably, the transient increase at P7 in *Rankl* expression observed in males coincided with increased *Runx2* expression in the same group, suggesting a coordinated alteration in bone homeostasis as a result of LDP exposure during early postnatal development. RANK ligand can also bind to osteoprotegerin (*Opg*) which inhibits osteoclast formation and activity by preventing the binding of RANK ligand to its receptor^(27)^. Similar to *Rankl,* over the early lifespan of females, *Opg* expression increased from P7 to P56 (Figure 5C). *Opg* gene expression in males (Figure 5D) also followed a pattern similar to that for its *Rankl* counterpart, peaking at P56, and LDP exposure did not cause differences in *Opg* expression in either sex from P7 to P56. Expression of cathepsin K (*Ctsk*) was similar in males and females during the early life span from P7 to P56 (Figure 5E-F), peaking at P56 in both sexes, without an LDP effect. Expression of tartrate-resistant acid phosphatase (*Acp5*), another gene representative of the mature active osteoclast, also was not affected by LDP exposure. In females, expression of *Acp5* was similar from ages P7 to P21 (Figure 5G). In males, *Acp5* expression peaked at P14 (Figure 5H). These findings suggest that early-life LDP exposure produced minimal changes in osteoclastic gene expression.

**Figure 5:**
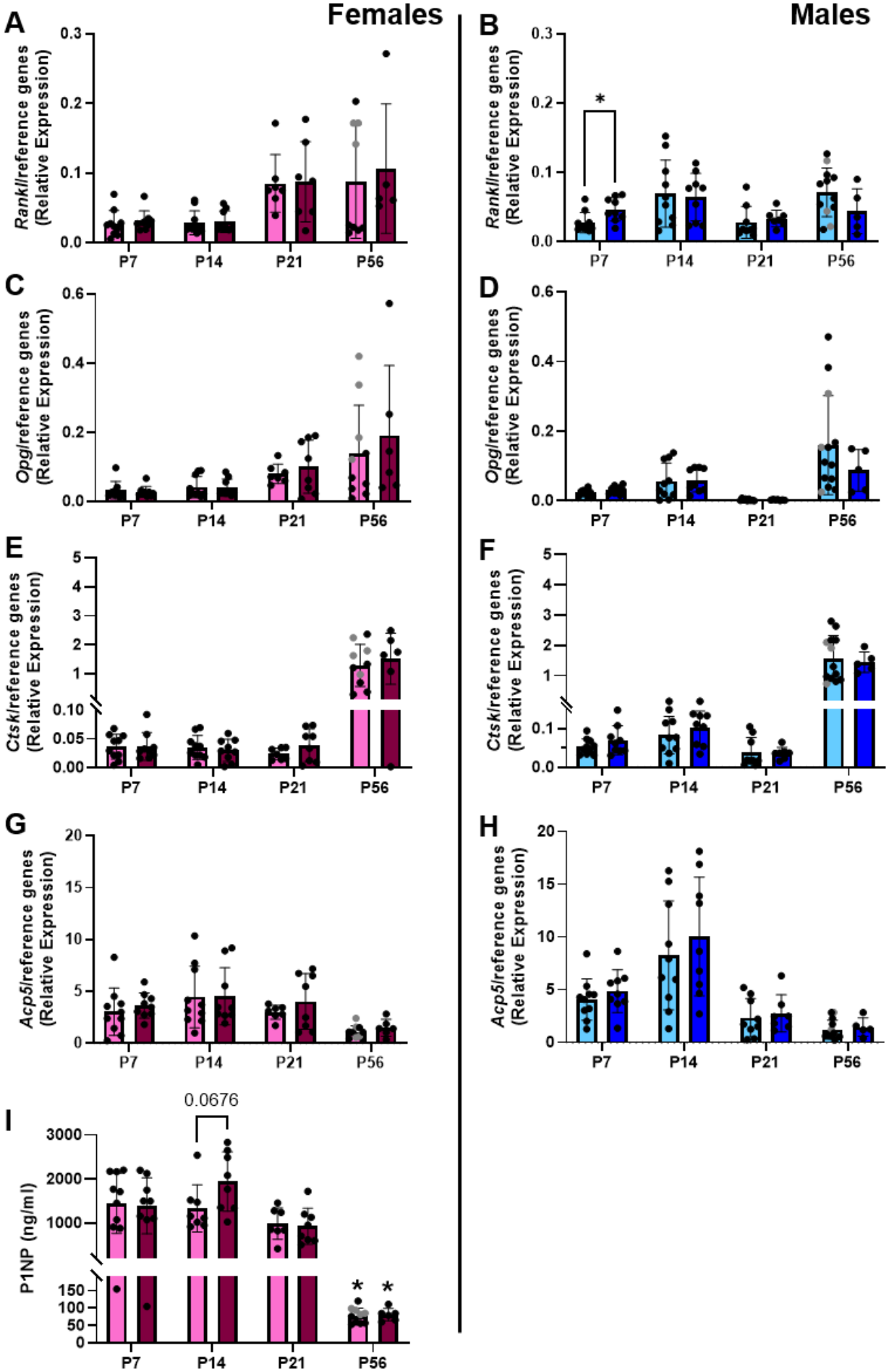
Bone turnover and osteoclastic gene expression in the whole tibia over time, and P1NP values in females. Total RNA was isolated from one whole tibia from each animal and qRT-PCR was performed. In female (pink) and male (blue) mice, gene expression was assessed for (A-B) *Rankl*, (C-D) *Opg,* (E-F) *Ctsk*, and (G-H) *Acp5.* 6-13 litters per group. (I) An ELISA was used to assess levels of procollagen type 1 N-terminal propeptide (P1NP) in the sera of female mice. 6-10 litters per group. Results are shown as Mean ± SD and analyzed using Mixed-Effects Analysis with Bonferroni correction for multiple comparisons. Exact *p*-values between 0.05 and 0.1 are indicated and significant *p*-values are shown as *: *p*<0.05. Pups from small litters (<6 pups) were euthanized at P56, results were pooled by litter and are plotted in grey : NAW females n=4, LDP females n=0, NAW males n=3, LDP males n=0.

Serum P1NP levels were measured in female mice since major changes in bone phenotype were observed only in females. P1NP levels reached a maximum around 1000-2000 ng/ml at P7 and P14, consistent with high bone formation rate at that age (Figure 5I), then declined by P21 before dropping dramatically (to ∼50-150 ng/ml) at P56, when mice generally reach their greatest trabecular bone mass. At P14, P1NP concentrations trended higher in LDP-exposed females than in controls (p = 0.0676). (Figure 5I).

### 3.4. LDP exposure alters tibial cortical and trabecular gene expression in females at P56

In addition to the whole tibia gene expression analysis, RNA was extracted from the separated trabecular and cortical bone compartments of P21 and P56 female and male mice. Given the distinct structural and functional properties, trabecular and cortical bone were analyzed separately to provide insights into compartment-specific gene expression. The P7 and P14 mice were excluded from this analysis due to difficulties separating these compartments in the tibia at these ages. In the trabecular bone, osteoblastic genes, *Runx2* (Supplemental Figure 3A-D), *Alpl* (Supplemental Figure 3E-H), *Col1a1* (Supplemental Figure 3I-L), and *Bglap* (Supplemental Figure 3Q-T) were not influenced by LDP exposure in either sex at both ages. *Ibsp* (Supplemental Figure 3M-P) and *Sost* (Supplemental Figure 3U-X) expression increased at P56 in females, but was unchanged in P21 females, P21 males, or P56 males. A similar pattern was seen for *Rankl* (Supplemental Figure 4A-D) and *Opg* (Supplemental Figure 4E-H). *Ctsk* (Supplemental Figure 4I-L)) and *Acp5* (Supplemental Figure 4M-P) were unaffected by LDP exposure in both sexes and ages. In summary, a group of osteoblastic genes in trabecular bone (*Bsp*, *Sost*, *Rankl*, *Opg*) showed parallel trends toward increased expression at P56 in LDP-exposed females. Cortical bone gene expression did not show any significant changes following LDP exposure (Supplemental Figures 5 and 6).

**Figure 6:**
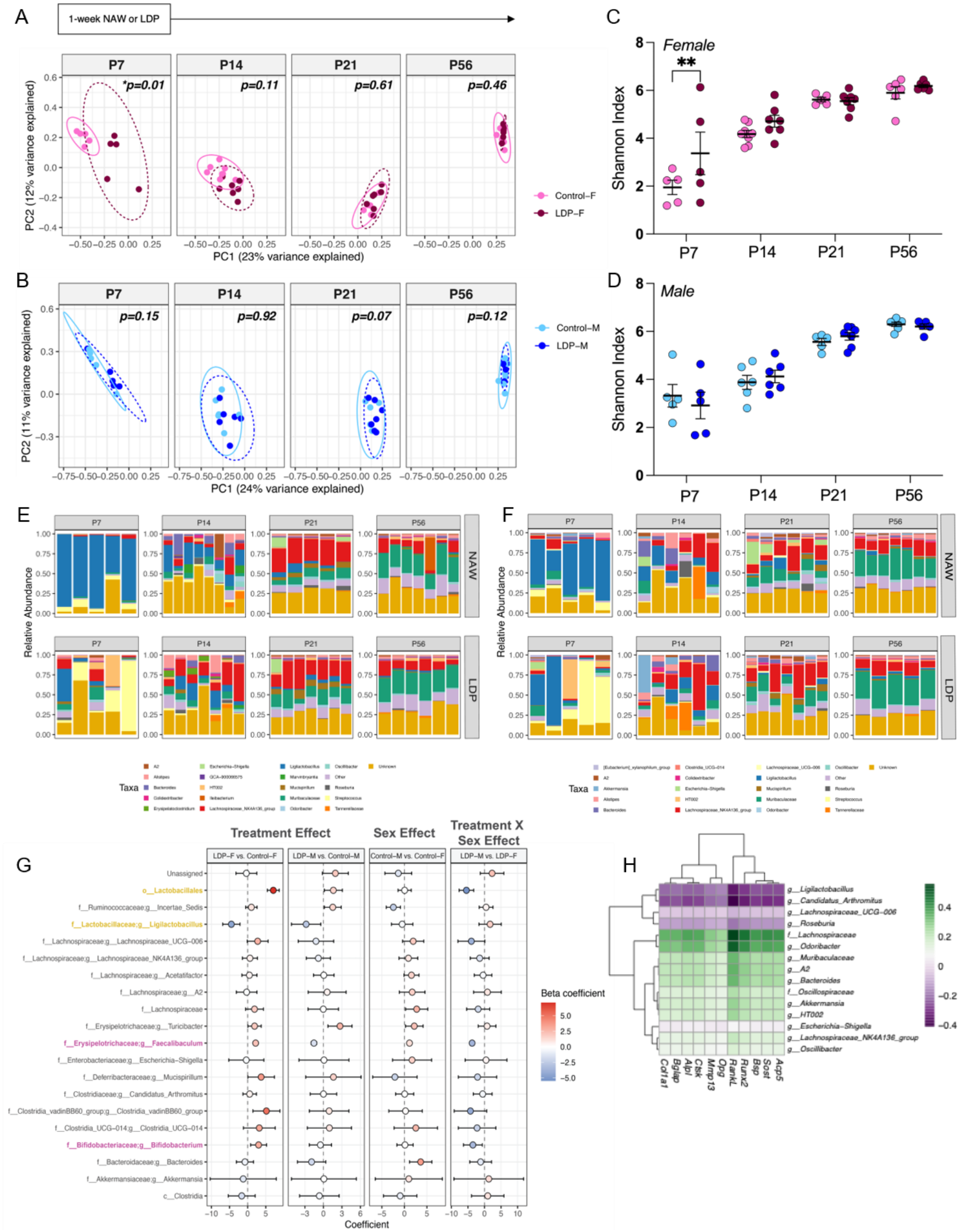
Short- and long-term effects of 1-week LDP exposure on the cecal microbiome. (A-B) Principal coordinate analysis (PCoA) of Bray–Curtis distances of the cecal microbiota from P7 to P56 in (A) female and (B) male mice. *p*-values for differences in community composition were determined by PERMANOVA. (C-D) Alpha-diversity (Shannon Index) of cecal microbiome at P7, P14, P21, and P56, in female (C) and male (D) mice after 1 week of LDP exposure. Results are shown as Mean ± SD and analyzed using two-way ANOVA with Šidák multiple comparison. *p*-values are shown as ** : *p*<0.01. For both sexes, *p*-values are < 0.0001 for age effect. (E-F) Stacked bar plots of the top 20 most abundant taxa at the genus level for (E) female and (F) male mice. Bars represent the mean relative abundance of each taxon and are colored according to taxonomic assignment. n=5–8 per group at each age. (G) MaAsLin3 analysis for differentially abundant bacterial taxa between Control and LDP mice at P7. Coefficients represent β-estimates from the linear models. Taxa are reported at the lowest identifiable taxonomic level, as indicated by the prefix: c, class; o, order; f, family; and g, genus. Taxa highlighted in yellow show similar responses to LDP in both sexes, whereas taxa highlighted in purple show sex-dependent responses to LDP. (H) Unsupervised clustering of correlations between cecal microbial taxa and selected bone genes in Control and LDP mice at P7. Color indicates the correlation coefficient (R). Overall correlation: R = 0.56.

### 3.5. LDP-exposure shifts microbiome populations, with a stronger effect in female mice

To evaluate the contribution of the gut microbiome to the observed bone development, for mice exposed from E18 to P7 to LDP or non-acidified water (NAW) alone as a control, we compared the cecal microbiota from P7 to P56 using 16S rRNA amplicon sequencing (Figure 6). P7 represents the final day of LDP exposure, when pups remain completely dependent on maternal milk. Between P14 and P21, pups transition from milk to solid food while remaining cohoused with their dam and littermates. By P56, mice have reached young adulthood and are ∼5 weeks post-weaning.

Microbiome β-diversity, which reflects differences in microbial community composition between samples, was assessed using Bray–Curtis dissimilarity indices^(28)^. In the first week of life, LDP exposure significantly shifted the cecal microbial population structure in females (Figure 6A), whereas only minor changes were observed in males (Figure 6B). Following the cessation of LDP exposure, differences between the Control and LDP microbial communities diminished, and they were indistinguishable by P56 across both females (Figure 6A) and males (Figure 6B).

Microbiome α-diversity, which reflects species richness and evenness within a sample, was assessed using the Shannon diversity index. In both males and females, regardless of treatment, α-diversity progressively increased with age (Figure 6 C, D), At P7, the LDP-exposed females had significantly increased α-diversity compared with the controls, but there were no further treatment-related differences.

At the genus-level the relative abundances of the major taxa and the maturation of the gut microbiome changed from P7 to P56. *Ligilactobacillus* was reduced during the antibiotic exposure ending at P7 in both females (Figure 6E) and males (Figure 6F). The *Lachnospiraceae-NK4A136* group family, known for their ability to produce short-chain fatty acids, rapidly expanded in LDP-exposed pups of both sexes, whereas their emergence in control mice occurred primarily around weaning. This earlier expansion indicates accelerated microbiome maturation in LDP-exposed pups. Following antibiotic cessation, the microbiome in the LDP-exposed pups recovered within a week and then the trajectory converged with that for Control mice.

Given the sexual dimorphism observed in bone development in response to early-life LDP exposure, we next examined the differentially abundant bacterial taxa between LDP-exposed and Control mice as well as sex-specific impact on the microbiome (Figure 6G). While order Lactobacillales increased in both sexes following LDP exposure, the magnitude of the increase was less in males. Although genus *Ligilactobacillus* (in yellow in Figure 6G and in blue in Figure 6E-F) within order Lactobacillales was reduced by LDP in both sexes, the degree of reduction was less pronounced in males than in females. Similarly, LDP exposure increased the *Clostridiales vadinBB60 group*, *Clostridiales UCG-014*, and *Lachnospiraceae-UCG006* in both sexes (Figure 6G). Clostridia and Lachnospiraceae are known for their ability to ferment complex carbohydrates and produce short-chain fatty acids. Their early expansion in LDP-exposed mice may reflect the antibiotic-induced depletion of previously dominant taxa, such as Lactobacillus, thereby creating ecological niches that facilitated their proliferation. The premature expansion of these taxa represents accelerated maturation of the gut microbiome in LDP-exposed mice. In contrast, LDP exposure favored *Faecalibaculum* and *Bifidobacterium* in female mice, but induced little to no change in males (in purple in Figure 6G). Together, these results demonstrate that LDP alters the microbiome in both sexes, with both treatment-specific and sex-specific effects.

To determine whether gut microbiome composition was associated with bone phenotypes, we performed a multivariate multi-omics integration analysis (Figure 6H). We observed a clear dichotomy in the associations between the gut microbiota and bone genes, regardless of sex. Specifically, genus *Ligilactobacillus*, species *Candidatus Arthromitus* (SFB), genus *Lachnospiraceae UCG-006*, and genus *Roseburia* correlated negatively with bone genes, whereas another cluster that is represented by genera *Odoribacter, Lactobacillus HT002*, and *Akkermansia* exhibited positive correlations (Figure 6H). Among all evaluated genes, *Rankl* showed the most extensive variation in relation to individual bacterial taxa.

Coinciding with our bone developmental outcomes, early-life LDP exposure shifted the gut microbiome in a sex-dependent manner with stronger effects in females for α-diversity and altered cecal community structure.

## 4. Discussion

Early-life short term LDP antibiotic exposure has lasting effects on bone metabolism and host physiology. Compared to NAW control mice, body weight of LDP-exposed mice showed an increase at P14 in males without any changes in body length, femur length, or DEXA-PIXImus bone mineral density (BMD). Nano-CT results showed LDP effects in a sex dependent manner with an increase in trabecular thickness at P21 and cortical thickness and BMD at P56, only in female mice. LDP exposure also influenced gene expression. In the whole tibia, *Runx2* and *Rankl* expression were elevated in LDP-exposed P7 male mice. In the tibial trabecular bone, *Sost*, *Rankl*, and *Opg* expression were increased in P56 female mice. However, the tibial cortical bone showed no significant gene expression changes in LDP-exposed mice. Coinciding with our bone developmental outcomes, early-life LDP exposure shifted the gut microbiome community in a sex-dependent manner with stronger effects in females at P7. Overall, the observed changes in microbiome and bone development following early-stage LDP exposure occur in an age- and sex-specific manner.

In our study, LDP exposure altered the microbiome population structure early in life, with the microbiome recovering following the cessation of antibiotic treatment. However, changes in the bone phenotype persisted into young adulthood at P56. By comparison, Cho et al.^(8)^ found that three weeks of subtherapeutic antibiotic exposure of female mice from P28 caused an increase in BMD (measured at P49), however the differences were no longer detectable after 7 weeks continuous exposure to P77. Cox et al.^(9)^ showed different LDP effects with exposure starting at birth or at weaning but lasting throughout life. Their DEXA-PIXImus data showed that only females had increased whole body BMD^(9)^. While our bone phenotype is more pronounced in females, the overall effects on bone microarchitecture show similar tendencies between sexes, unlike that observed by Cox et al.^(9)^. However, we used C57Bl/6NTac mice while Cox et al.^(9)^and Cho et al.^(8)^ both used C57Bl/6J mice from Jackson Laboratories. Differences in mouse substrain and source as well as in study design may have contributed to the distinct bone phenotypes observed between the studies. Nevertheless, the findings collectively underscore the importance of the timing of antibiotic disturbance of the gut microbiome in shaping bone development.

Analysis of whole tibia gene expression revealed a concurrent increase of *Runx2* and *Rankl* expression in LDP-exposed male mice at P7. Elevated *Runx2* expression can be linked to elevated *Rankl* expression in osteoblasts, increasing osteoclastogenesis^(29)^. By P14, the elevation of *Runx2* and *Rankl* expression was no longer present in the whole tibia analyses, coinciding with the recovery of the LDP-altered microbiome. Our more refined trabecular and cortical qPCR and nCT results further showed no altered osteoclastic tendencies in males at P21 and P56; the effects from elevated *Runx2* and *Rankl* expression at P7 were lost by P21. Although microbiome alterations were more pronounced in female mice at P7, changes in whole-tibia gene expression were predominantly observed in males at the same time point indicating the lack of a one-to-one relationship.

Assessment of gene expression in the separated tibial trabecular and cortical bone at P21 and P56 showed stronger LDP effects in females than males, aligning with our microbiome and bone microarchitectural analyses. In trabecular bone, P56 females had parallel increases in *Sost*, *Rankl*, and *Opg* expression, which suggests increased bone turnover. Given the effects of LDP on gene expression seen in the female trabecular bone but not the whole bone in young adulthood, analysis of the isolated bone compartments at earlier ages (P7 and P14) might have greater sensitivity about the effects of a perturbed microbiome on early life bone gene expression. Consistent with independent metabolic studies (Zhang et al., unpublished data), genus *Ligilactobacillus* was significantly underrepresented in LDP-exposed mice of both sexes, and its reduction strongly correlated with the expression of bone marker genes; at the least, its presence is a strong marker for eventual bone phenotypes. Although bone development is highly sex- and hormone-dependent^(30)^, we saw divergent phenotypes in neonates as young as 1 week. LDP-exposed male and female mice differed significantly in the abundance of order Lactobacilliales, genius *Faecalibacterium*, and genus *Bifidobacterium*; these might be explored in future studies to determine their individual roles in the sex-specific bone phenotypes observed. Further interaction analysis between treatment and sex revealed a sex-dependent, taxon-specific response to LDP exposure in which females exhibited greater sensitivity to LDP disruption, offering potential explanations for the distinct bone phenotypes observed between sexes. Since these female mice are pre-pubertal, this effect is unlikely due to sex hormones; thus, use of the Four Core Genotype mouse model could assess whether the LDP effect is due to estradiol or contributions from the X chromosomes^(31)^.

While the results from this study showed distinct sex- and age-dependent effects of early-life LDP exposure, there are also limitations to consider. One issue throughout this study was the difficulty of studying bone phenotypes in very young mice. At P7 and P14, the DEXA-PIXImus does not detect mineralization in the long bones due to low resolution, resulting in less reliable data. According to the manufacturer, mice should be between 10 g and 50 g for accurate measurements of small animals. In our mouse model, mice reach that desired weight at P21. Additionally, there were no differences in BMD as resolved by DEXA-PIXImus in the P21 and P56 mice despite a significant difference shown by nCT; this may reflect the low spatial resolution of the DEXA-PIXImus compared with nCT. However, for nCT, the P7 and P14 femurs and vertebrae were too small to be reliably analyzed. Accurate nCT analysis requires voxel size to be sufficiently small relative to the structural features being measured, since inadequate spatial resolution can reduce the accuracy of segmentation and morphometric measurements^(16)^. Similarly, the bones of the younger mice (P7 and P14) could not be separated into their trabecular, cortical, and bone marrow components for qPCR analyses due to their small size.

Overall, this study provides evidence that short-term early-life exposure to low-dose penicillin producess lasting effects on bone metabolism, microarchitecture, and gene expression that persist beyond the exposure period. Female and male mice showed several sex- and age-dependent alterations in bone architecture, bone mineral density, and expression of genes involved in bone formation and remodeling in response to early life LDP exposure. These findings support the hypothesis that disruption of the developing gut microbiome during a critical window of postnatal development can influence skeletal maturation. While the precise mechanisms underlying these effects remain to be determined, this work provides further evidence for the importance of the gut-bone axis in early-life skeletal development. The present study provides a foundation for future studies investigating the microbiome, immune signaling, and microbial metabolites as mediators of long-term bone health.

---

**Supplemental Figure 1:**
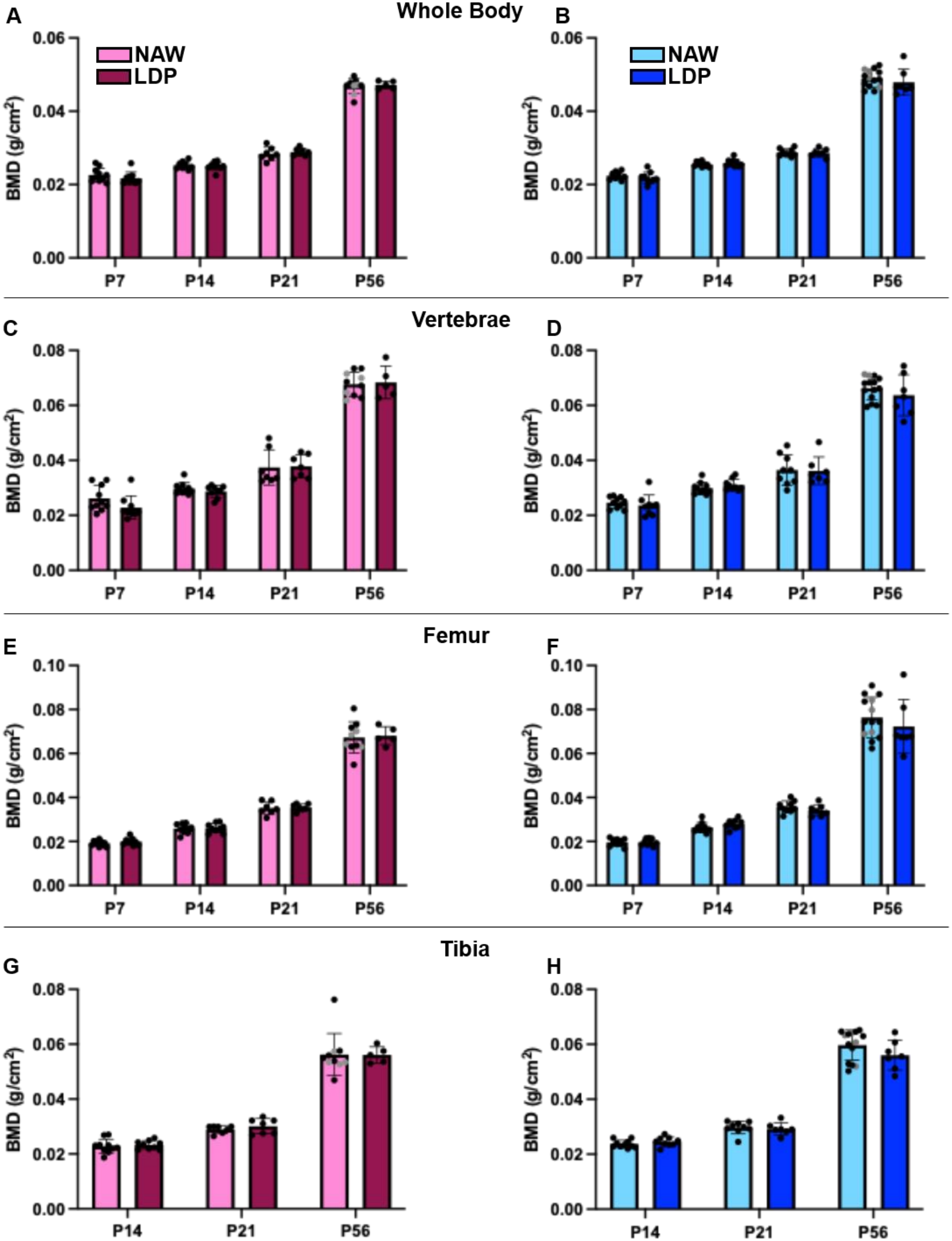
Bone mineral density in mice during postnatal life. Bone mineral density (BMD) was assessed by DEXA-PIXImus at euthanasia in the (A-B) whole body, (C-D) lumbar vertebrae, (E-F) femur, and (G-H) tibia of females (pink) and males (blue). 5-14 litters per group. Results are shown as Mean ± SD and analyzed using Mixed-Effects Analysis with Bonferroni correction for multiple comparisons. Pups from small litters (<6 pups) were euthanized at P56, results were pooled by litter and plotted in grey: NAW (control) females n=4, LDP females n=0, NAW males n=4, LDP males n=0.

**Supplemental Figure 2:**
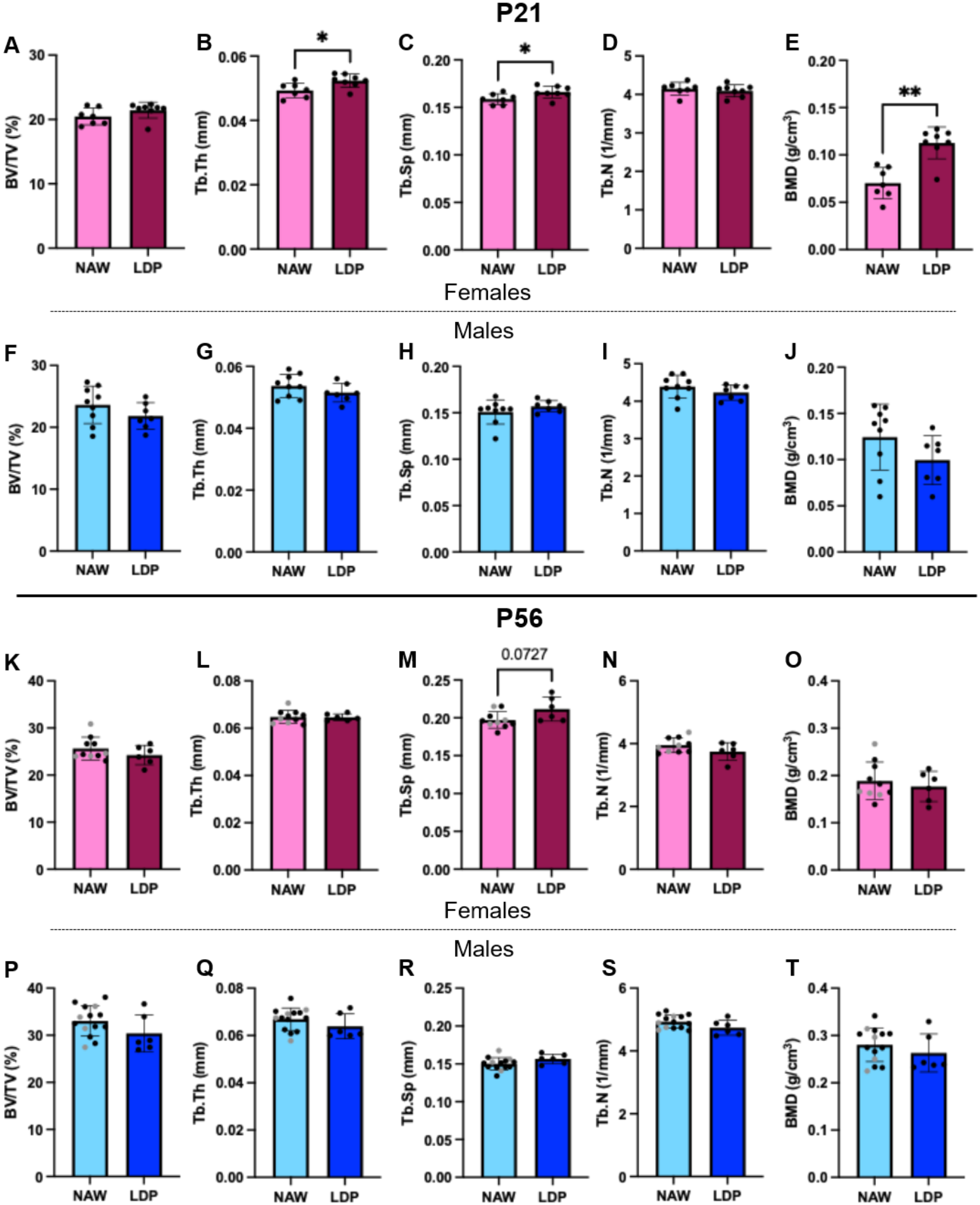
Bone trabecular microarchitecture of vertebrae. (A-J) Vertebrae of P21 mice were examined for high-resolution nCT of trabecular bone microarchitecture: (A) trabecular bone volume (BV/TV), (B) trabecular thickness (Tb.Th), (C) trabecular separation (Tb.Sp), (D) trabecular number (Tb.N) and (E) bone mineral density (BMD) in female mice; and (F) BV/TV, (G) Tb.Th, (H) Tb.Sp, (I) Tb.N and (J) BMD in male mice. (K-T) Vertebrae of P56 mice were examined for trabecular bone microarchitecture: (K) BV/TV, (L) Tb.Th, (M) Tb.Sp, (N) Tb.N and (O) BMD in female mice; and (P) BV/TV, (Q) Tb.Th, (R) Tb.Sp, (S) Tb.N and (T) BMD in male mice. 6-14 litters per group. Results are Mean ± SD, and datasets were tested for normality before using either Welch’s *t* test or Mann-Whitney nonparametric test. Exact *p*-values between 0.05 and 0.1 are indicated and significant *p*-values are shown as *: *p*<0.05 and *\*\*:p<*0.01. Pups from small litters (<6 pups) were euthanized at P56, results were pooled by litter and plotted in grey: NAW (control) females n=4, LDP females n=0, NAW males n=4, LDP males n=0.

**Supplemental Figure 3:**
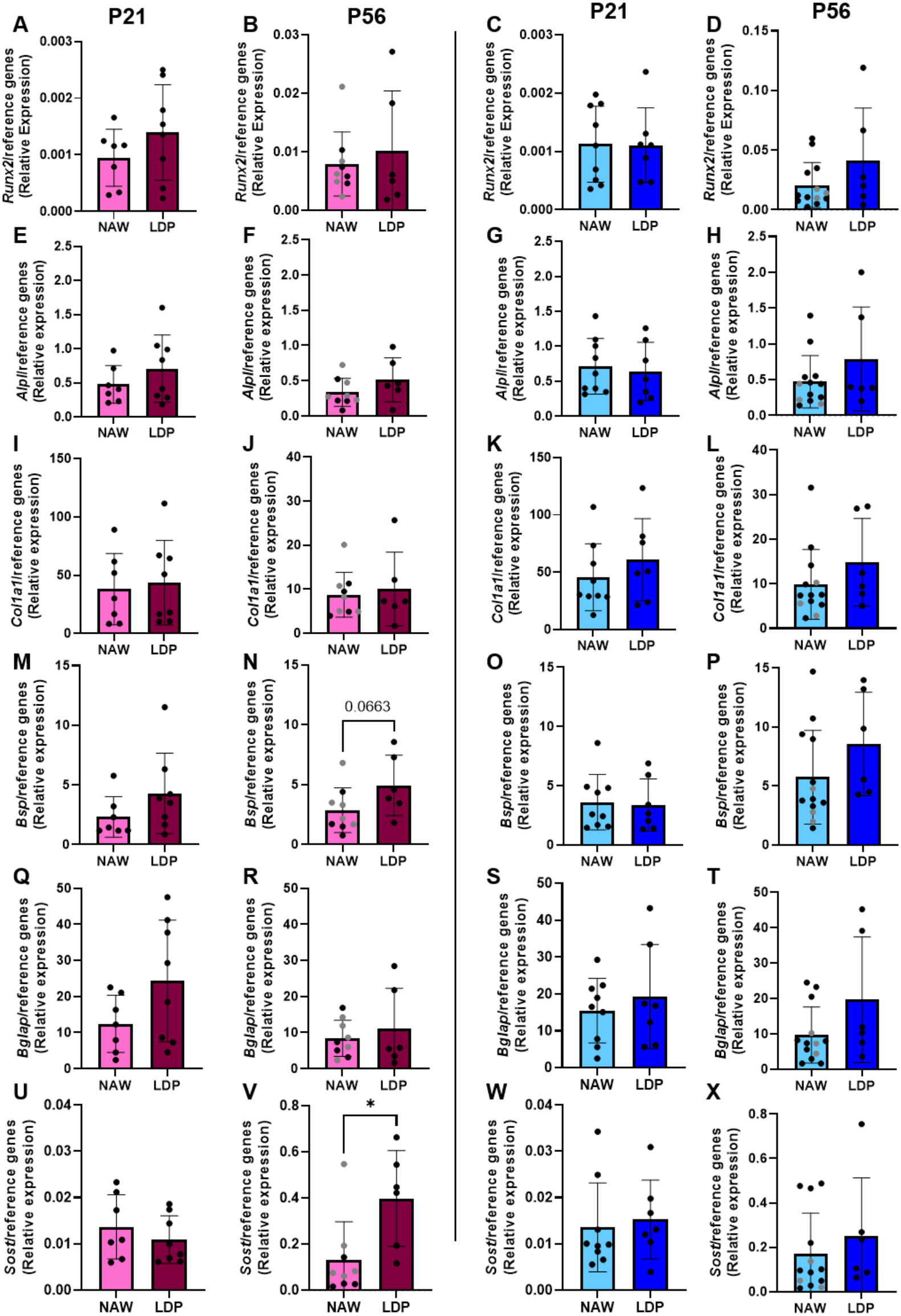
Osteoblastic gene expression in trabecular area. One tibia from each mouse, at P21 and P56, was divided into trabecular-rich bone, cortical bone (osteocyte-rich bone), and bone marrow. Total RNA was isolated and qRT-PCR was performed to assess osteoblastic gene expression in the tibial trabecular bone of female (pink) and male (blue) mice at ages P21 and P56 : (A-D) *Runx2*, (E-H) *Alpl,* (I-L) *Col1a1*, (M-P) *Bsp,* (Q-T) *Bglap,* and (U-X) *Sost.* 5-13 litters per group. Results are shown as Mean ± SD, and datasets were tested for normality before using either Welch’s *t* test or Mann-Whitney nonparametric test. Significant *p*-values are shown as *: *p*<0.05. Pups from small litters (<6 pups) were euthanized at P56 and data pooled and are plotted in grey: NAW females n=4, LDP females n=0, NAW males n=3, LDP males n=0.

**Supplemental Figure 4:**
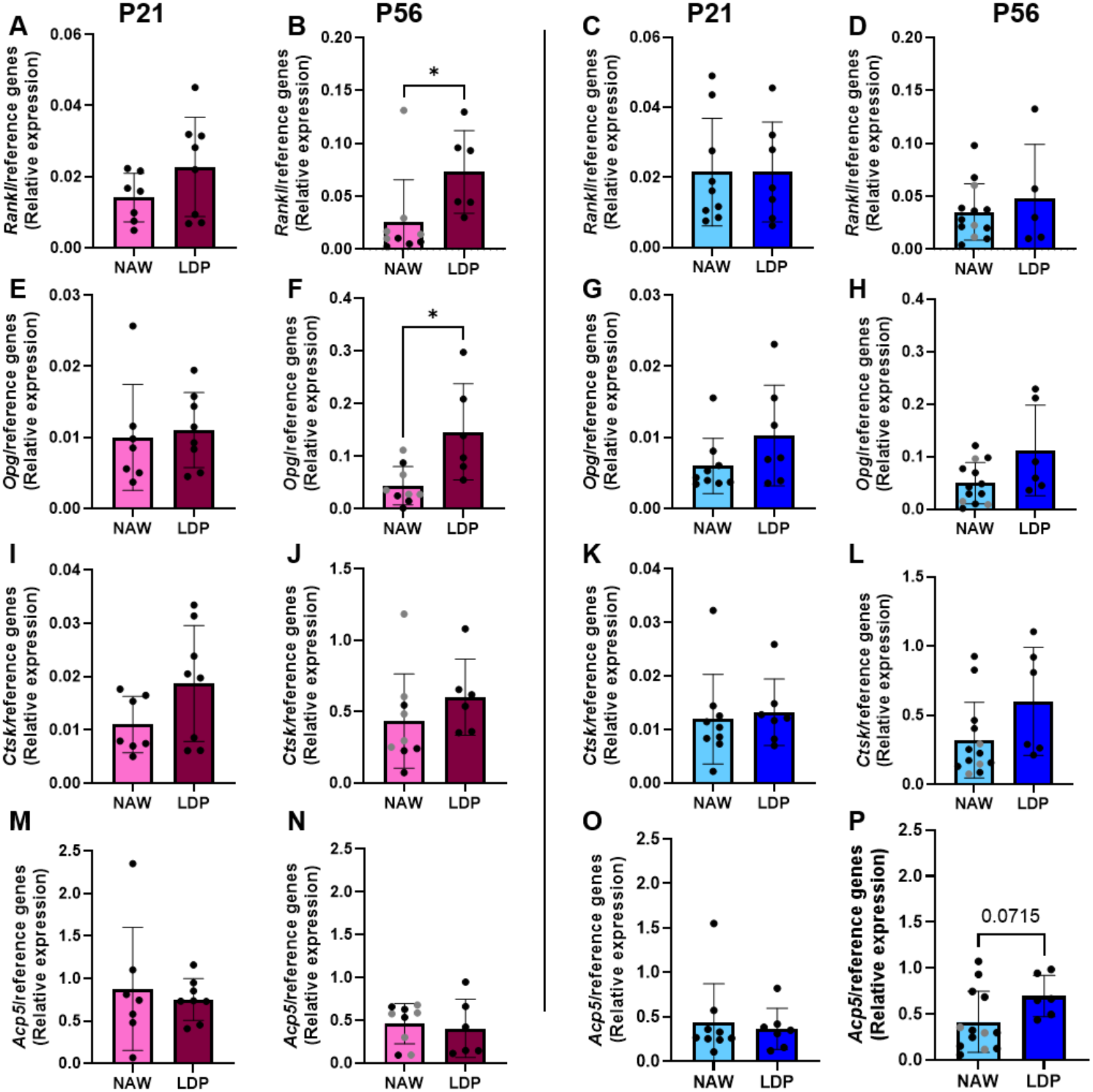
Bone turnover and osteoclastic gene expression in trabecular area. One tibia from each mouse, at P21 and P56, was divided into trabecular-rich bone, cortical bone (osteocyte-rich bone), and bone marrow. Total RNA was isolated and qRT-PCR was performed to assess bone turnover and osteoclastic gene expression in the tibial trabecular area of female (pink) and male (blue) mice at ages P21 and P56 : (A-D) *Rankl*, (E-H) *Opg*, (I-L) *Ctsk*, and (M-P) *Acp5*. 5-13 litters per group. Results are shown as Mean ± SD, and datasets were tested for normality before using either Welch’s t test or Mann-Whitney nonparametric test. Exact *p*-values between 0.05 and 0.1 are indicated and significant *p*-values are shown as *: p<0.05. Pups from small litters (<6 pups) were euthanized at P56, results were pooled and plotted in grey: NAW females n=4, LDP females n=0, NAW males n=3, LDP males n=0.

**Supplemental Figure 5:**
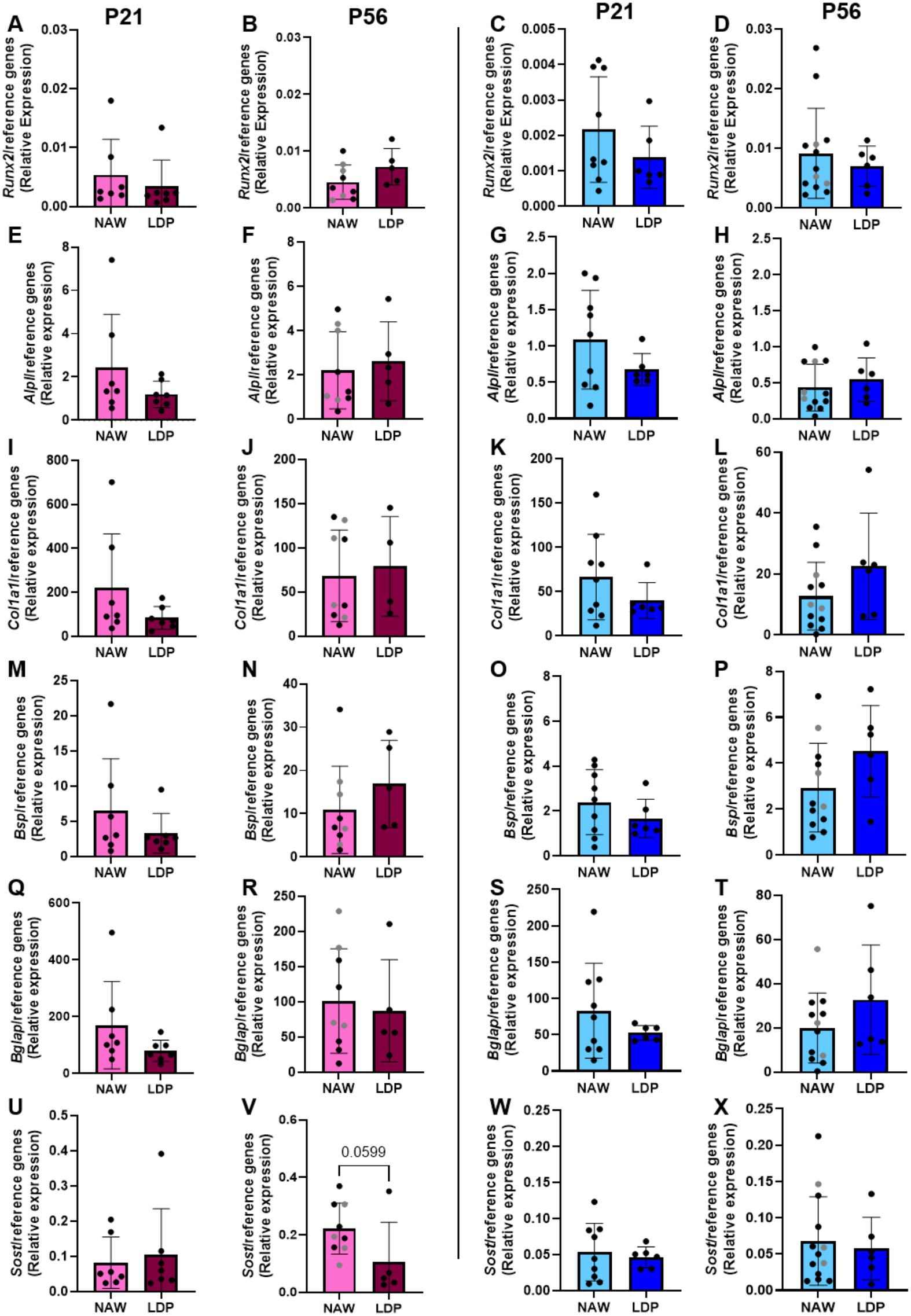
Osteoblastic gene expression in cortical bone. One tibia from each mouse, at P21 and P56, was divided into trabecular-rich bone, cortical bone (osteocyte-rich bone), and bone marrow. Total RNA was isolated and qRT-PCR was performed to assess osteoblastic gene expression in the tibial cortical bone of female (pink) and male (blue) mice at ages P21 and P56 : (A-D) *Runx2*, (E-H) *Alpl,* (I-L) *Col1a1*, (M-P) *Bsp,* (Q-T) *Bglap,* and (U-X) *Sost.* 5-13 litters per group. Results are shown as Mean ± SD, and datasets were tested for normality before using either Welch’s *t* test or Mann-Whitney nonparametric test. Significant *p*-values are shown as *: *p*<0.05. Pups from small litters (<6 pups) were euthanized at P56, data pooled and are plotted in grey: NAW females n=4, LDP females n=0, NAW males n=3, LDP males n=0.

**Supplemental Figure 6:**
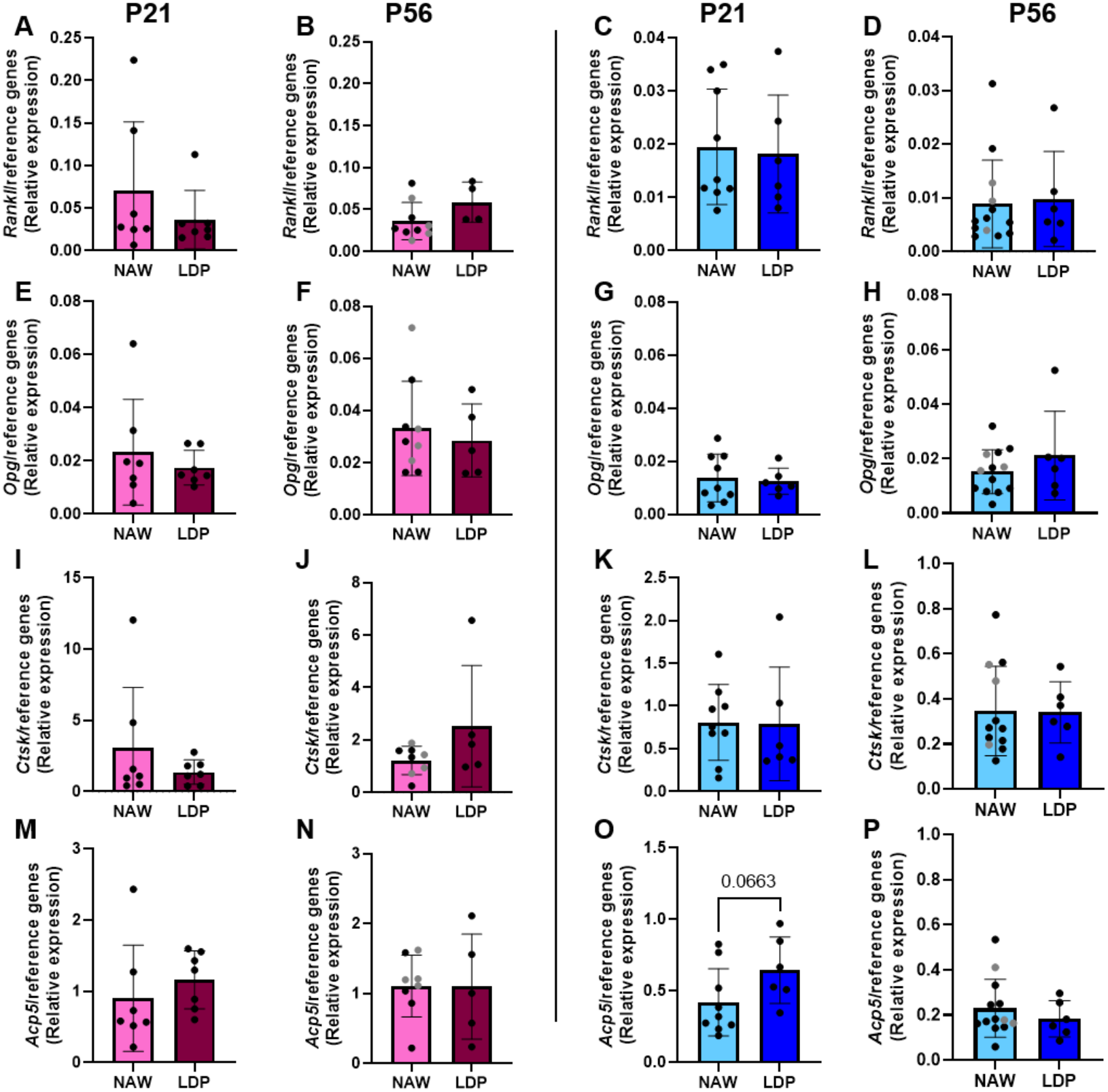
Bone turnover and osteoclastic gene expression in cortical bone. One tibia from each mouse, at P21 and P56, was divided into trabecular-rich bone, cortical bone (osteocyte-rich bone), and bone marrow. Total RNA was isolated and qRT-PCR was performed to assess osteoblastic and osteoclastic gene expression in the tibial cortical bone of female (pink) and male (blue) mice at ages P21 and P56 : (A-D) *Rankl*, (E-H) *Opg*, (I-L) *Ctsk*, and (M-P) *Acp5*. 5-13 litters per group. Results are shown as Mean ± SD, and datasets were tested for normality before using either Welch’s t test or Mann-Whitney nonparametric test. Exact *p*-values between 0.05 and 0.1 are indicated and significant *p*-values are shown as *: p<0.05. Pups from small litters (<6 pups) were euthanized at P56, results were pooled and plotted in grey: NAW females n=4, LDP females n=0, NAW males n=3, LDP males n=0.

